# Altitude-associated genetic variation is highly repeatable in 11 species of tropical butterflies

**DOI:** 10.64898/2026.12.05.769174

**Authors:** Sara Sorkhabi, Henry L. North, Patricio A. Salazar-Carrion, Caroline N. Bacquet, Gerardo Lamas, Ian A. Warren, Karin Näsvall, Nicol Rueda-M, Fernando A. Seixas, Kanchon Dasmahapatra, Mathieu Joron, Marianne Elias, Joana I. Meier, Chris D. Jiggins

## Abstract

The extent to which similar evolutionary outcomes arise in different lineages exposed to the same selective pressures is a fundamental question in evolutionary biology. Repeatability at the genetic level is thought to depend on factors such as phylogenetic distance and pleiotropy, though this is poorly understood across taxa. Adaptation to elevational gradients presents a natural laboratory to test repeatability, as distantly related species must contend with similar environmental stresses. Here, we analyse genomic data from 1,760 individuals across 11 tropical butterfly species spanning two clades that diverged ∼77 million years ago. We quantify genetic repeatability by identifying loci associated with altitude within each species and testing whether the same gene families are repeatedly implicated across independent lineages. We report strong evidence for genetic repeatability, identifying nine homologous genes disproportionately associated with altitude across all species. We also show that genes expressed in many tissue types, a measure of high pleiotropy, are disproportionately prone to repeatability. These results demonstrate remarkably high genetic repeatability in altitude adaptation across highly divergent lineages despite the limitations imposed by pleiotropy. Our findings have implications for understanding lepidopteran responses to environmental stressors that mimic elevational gradients, including climate change.

## Introduction

The role chance and necessity play in driving evolutionary processes has been a longstanding question in evolutionary biology. Whether mutations arise, survive genetic drift and become fixed are all stochastic processes that can change the fitness effects of subsequent mutations [1,2]. Natural selection, however, is a deterministic force favouring traits that improve fitness [2]. These processes can be conceptualised on a fitness landscape, in which genotypes occupy positions in a multidimensional genetic space with fitness represented by their height [3,4]. Which routes through this landscape are available to an evolving population depends partly on its evolutionary history which can act in two distinct ways. First, the traits populations inherit from their ancestors sets their starting position on the landscape. Closely related populations and species therefore tend to occupy nearby regions of phenotypic space meaning shared ancestry, rather than natural selection, can account for part of any similarity in their evolutionary responses [5–7]. Second, populations move across the landscape through a combination of deterministic processes, which arise from selection, and contingent processes. These are often intertwined [2], with contingent events in a population’s past shaping where it goes next. For instance, an earlier mutation can alter the fitness effects of subsequent mutations, making some evolutionary trajectories accessible and others not. This dependence of subsequent evolutionary outcomes on preceding events is termed ‘historical contingency’ [2,8]. A tractable way to ask how these forces combine is to ask how repeatable evolution is, the question captured by Stephen Jay Gould’s thought experiment “replaying the tape of life” [9].

Empirical work on a variety of systems suggests that the answer varies depending on the level examined. Different degrees of repeatability are seen when comparing specific mutations [10], genes [11], developmental pathways [12], and more complex phenotypes [13,14]. Phenotypic repeatability can be detected across remarkably deep evolutionary timescales. Insects, bats, and birds evolved active flight abilities independently, without a shared flying ancestor, converging on similar force-generating mechanisms in response to shared aerodynamic constraints [15–18].

Genetic repeatability is less well characterised. Some genes are reused over long evolutionary distances, such as *Mc1r* in adaptive pigmentation across vertebrates [19]. Similarly, the long non-coding RNA *Ivory* is involved in wing pattern evolution across Lepidoptera as divergent as the moth *Chetone histrio* and members of the Ithomiini clade which diverged ∼120 Ma [20–22]. Most genes and traits, however, fall somewhere in between highly repeatable and wholly contingent.

Genetic repeatability is expected to decline with increasing phylogenetic distance [23–27], partly due to the role the source and availability of standing variation play in determining repeatability. Closely related populations can respond similarly using shared standing variation or by acquiring adaptive alleles through gene flow, whereas divergent lineages are increasingly likely to depend on independently arising mutations [28]. Thus, the probability of arriving at the same genetic ‘solution’ depends both on which variants are available to a lineage and on the phylogenetic timescale over which repeatability is assessed [23,28,29].

Genetic architecture, such as polygenicity and pleiotropy, also shape repeatability. Polygenicity allows multiple combinations of genes to produce the same phenotypic outcome, which can lower genetic repeatability across independent populations [30–32]. The role of pleiotropy is less clear, partly due to the term’s varying definitions across fields leading to contrasting predictions about the relationship. In the tradition of developmental biology, pleiotropy is a phenomenon whereby a single locus affects two or more distinct phenotypic traits [33]. In population genetics, pleiotropy is the number of trait dimensions that change with a mutation at a particular locus [34,35]. On one hand, it has been argued that if more pleiotropic genes have larger effect sizes, then under a model of migration-selection balance we would expect large-effect alleles to be disproportionately and repeatedly involved in local adaptation [36–38]. On the other, if low pleiotropy instead means expression in fewer tissues and at fewer life stages, less pleiotropic genes should be less constrained and therefore reused more often, as the “cost of complexity” hypothesis predicts [35,39]. Low pleiotropy has been proposed to explain the repeated reuse of *Mc1r* and *ivory.* [35,40,41].

Pleiotropy can be quantified through experimental perturbation of gene function, genotype–phenotype associations across multiple traits, and the number of processes a gene participates in [42–45]. However, no single measure seems to capture all dimensions of pleiotropy. The extent to which a gene is expressed across tissues can be quantified using measures of tissue specificity, such as the τ statistic [46]. This provides a proxy for one dimension of pleiotropic constraint. Genes expressed across many tissues, i.e., with higher expression breadths, are potentially involved in a greater number of biological processes, whereas tissue-restricted genes may have effects confined to a narrower range. Tissue specificity, or reverse expression breadth, can hence be used as a proxy for pleiotropy, with broadly expressed genes considered to have greater pleiotropic potential [27]. A complementary dimension is a gene’s position in a co-expression network, where genes with high connectivity or centrality, i.e., whose expression covaries with many others, are likely to influence more processes, and show stronger purifying selection [47–49]. Together with tissue specificity, network centrality has been used to test whether pleiotropy predicts repeated adaptation [27]. These measures provide a means of testing whether pleiotropic potential influences how often a gene is re-used.

These constraints on genetic repeatability, imposed by genomic architecture, may be particularly important in local adaptation, where divergent selection acts among populations despite their potential exchange of alleles through gene flow [50]. Altitudinal gradients are well suited to testing these ideas. Environmental conditions change sharply over short distances, and multiple species experience the same gradient at once. This provides natural replication to address whether the same genes underlie adaptation in independent lineages [51]. Many factors change with elevation, including species composition, forest structure, oxygen availability, ultraviolet radiation and temperature. Temperature is the most readily quantified. In the lowland Amazon forest canopy, mean daily maxima are ∼27°C, with readings above 40°C at some times of year; at ∼2,000 m, mean daily maxima are ∼22°C and rarely exceed 30°C [52]. Ectotherms, such as butterflies, can to some extent compensate for temperature extremes behaviourally [53,54]. However, high-altitude populations will have much lower tolerance of heat extremes, and species with poor thermoregulatory capacity show the greatest elevational range shifts in response to recent warming [55,56]. Over an elevational range of ∼800 m, the range of temperatures experienced by these ectotherms can vary markedly. Temperature also directly affects enzyme function, and cold-adapted microbial enzymes, for example, tend to denature at lower temperatures [57,58]. This suggests that genes with metabolic and catalytic functions may be recurrent targets of altitude-driven selection [52].

Despite growing evidence that local adaptation can involve repeated genetic changes, we know much less about how far across evolutionary time this repeatability persists, or which properties make some genes more likely than others to be repeatedly recruited. In tropical butterflies, found across the Andes and the Amazons, there is repeated genetic differentiation between independently evolved high- and low-altitude populations of *He. erato* and *He. melpomene*, diverged ∼13 Ma [59], but relatively little molecular parallelism between the two [26], which suggests that repeatability at the genetic level may decline rapidly with evolutionary divergence. This, however, leaves open whether shared targets of altitude adaptation remain detectable across much deeper phylogenetic timescales. More broadly, comparative studies are increasingly identifying gene reuse in local adaptation across distantly related lineages [27], though the characteristics that predispose particular genes to repeated recruitment remain poorly understood.

To address these gaps, we test genetic repeatability of adaptation to altitude in two rapidly diversifying clades of Nymphalidae: Heliconiini and Ithomiini, which diverged ∼77 Ma (Fig 1A) [22,60,61]. Members of both clades abundantly occur across a shared altitudinal gradient [62,63], and together, form natural ‘replay experiments’ where independent lineages contend with the same environmental pressures. These ‘replay experiments’ enable tests of whether similar genomic solutions are repeatedly recruited in response to the selective pressures imposed by altitude. Here, we assemble a whole-genome resequencing dataset from 1,760 individuals sampled from sea-level up to ∼2,000 m, sequence data for 138 individuals generated here for the first time (Fig 1B, C). Using genome-wide association studies combined with PicMin, an order statistics-based repeatability framework [64], we ask whether genic repeatability in local adaptation to altitude is detectable across deep evolutionary time. We then ask whether recombination rate and pleiotropy predict repeatability in association with altitude. As the analyses presented here identify repeated association at the homologue level rather than establishing the evolutionary origin of individual adaptive alleles, we refer to these patterns primarily as genetic repeatability or gene reuse [29].

**Fig 1.**
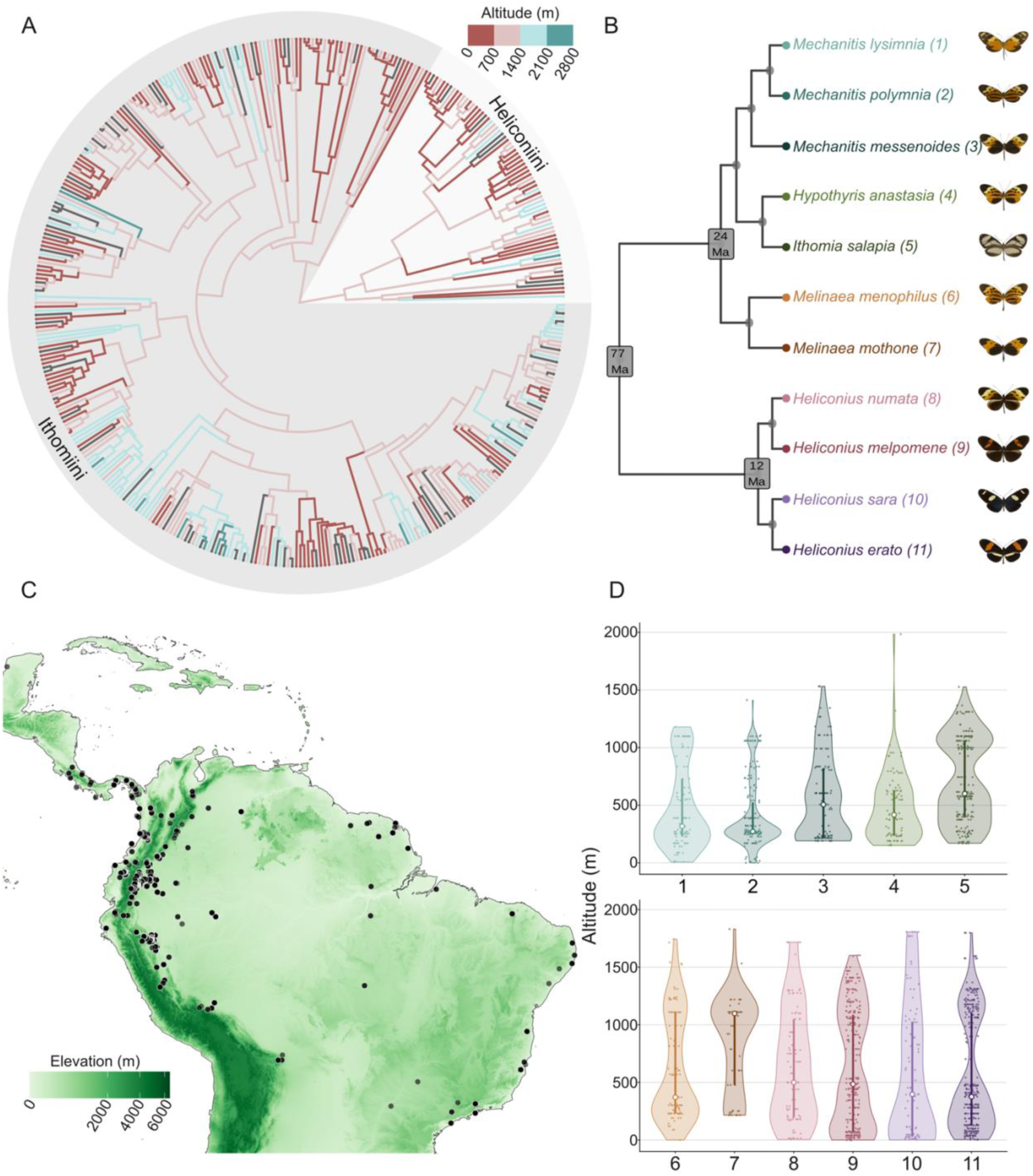
Study design. (A) Members of the two clades exist across a variety of elevational gradients. Stem branches between tribes shortened for display (true divergence as per ape::chronos 84.5 Ma; drawn at 31.4 Ma). (B) The 11 species used in this study, visualised on a tree derived from orthology analyses. Branch tips are coloured by species. (C) Sampling locations of all individuals across species. (D) Altitudinal ranges of sampled individuals, numbers correspond to species in Panel B.

## Results

### Within-species altitude association

Genome-wide association tests revealed loci significantly associated with altitude in all but two species: *Heliconius numata* and *Ithomia salapia*, with the latter likely due to individuals that were considered subspecies as the time being in fact separate species. The number of significant SNPs varied across species, reflecting differences in sample size, altitudinal range, and population structure. To the extent that the association tests describe the genetic architecture of altitudinal adaptation, this points to a polygenic basis for adaptation to altitude (S1 Fig). The species with few or no individual significant hits retained sub-threshold signals that contributed to downstream repeatability analyses.

### Repeatability of altitude-association across taxa

We identified 46 orthogroups as repeatedly associated with altitude in at least three lineages (q < 0.01) using an PicMin, an order statistics method that quantifies whether an orthogroup’s association statistics are consistently high across lineages relative to each species’ genome-wide distribution. Of the 46 orthogroups we identified, nine were repeated in all 11 species, 11 in 10 and six in nine species (Fig 2A). This exceeds the 0.41 ± 0.75 orthogroups expected to be significantly repeated in at least two lineages under 1,000 null permutations (Fig 2B) and 0.05 ± 0.21 expected to be repeated in all 11 lineages by chance (Fig 2C). Driving-gene positions of orthogroups repeated in at least nine lineages are shown on the *Mechanitis polymnia* assembly in Fig. 2B, and on the other assemblies in S2 Fig.

**Fig 2.**
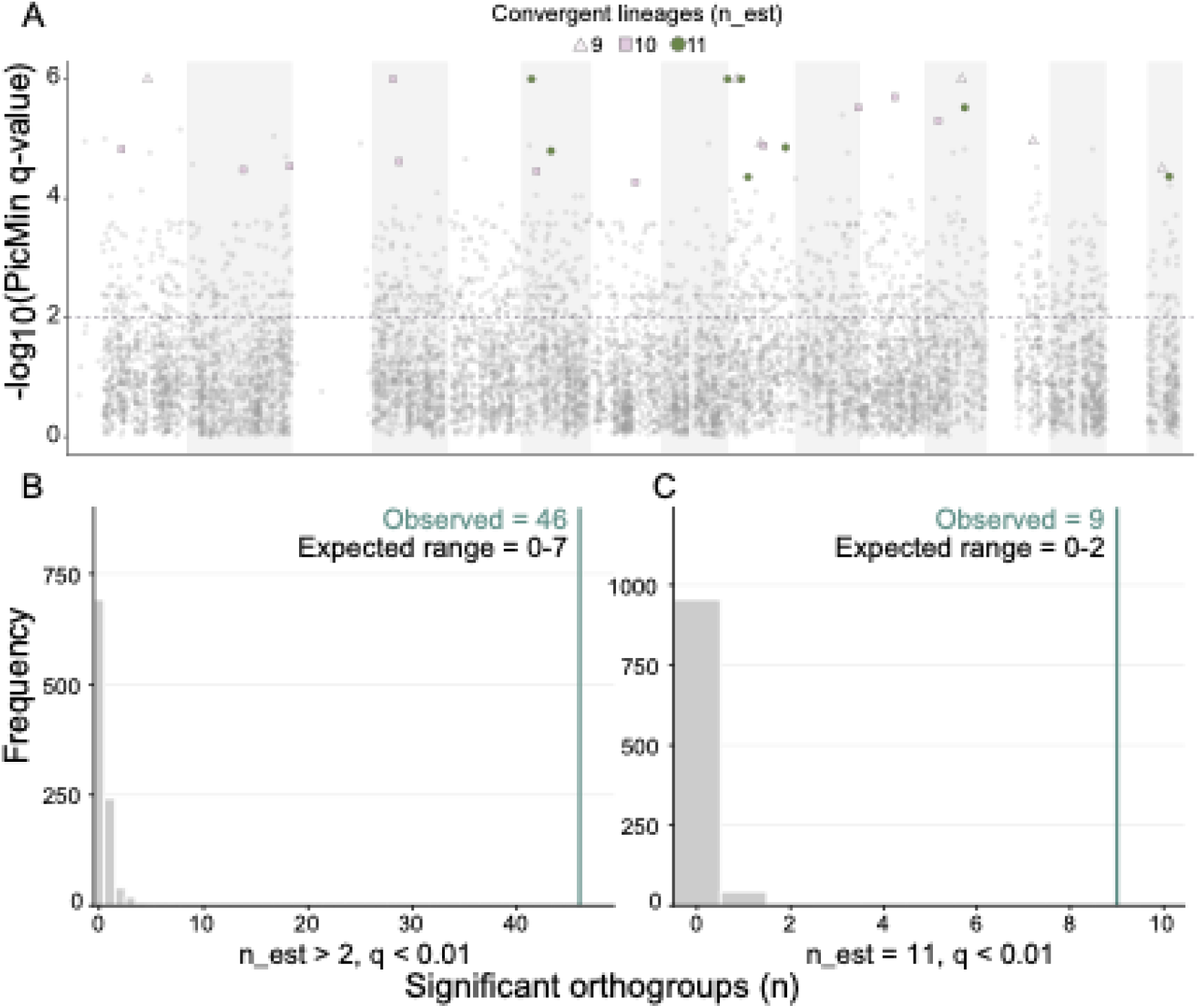
Repeated association with altitude across 11 species. (A) PicMin results for each orthogroup, plotted at the position of its driving gene on the *Mec. polymnia* assembly. Orthogroups significant in 9, 10 or 11 lineages are shown as triangles, squares and circles. The dashed line marks q = 0.01. (B, C) Number of significant orthogroups (q < 0.01) in 1,000 permutations of altitude (grey) compared with the observed number (vertical line). B shows orthogroups repeated in more than two lineages, and C those repeated in all 11.

Repeated orthogroups were largely robust to how altitude was defined. A categorical analysis, with high and low altitude defined relative to each species’ range, identified 118 repeated orthogroups. Twenty-eight of these overlapped with the continuous set, compared with 0.6 expected by chance (Fisher’s exact test, OR = 142, 95% CI 73– 284, p < 10^-16^). Most shared orthogroups were repeated in eight or more lineages in both analyses (21 and 20 of 28). As both analyses used the same genotypes, this shows that the identity of repeated orthogroups is robust to the definition of altitude, but not that they are independently replicated. PicMin evidence was also positively correlated between clades (Spearman ρ = 0.17, p < 10^-52^). This indicates repeatability is not driven by either clade alone but is rather consistent with independent reuse across clades.

### Recombination rate and repeatability

Recombination rate can positively influence adaptation, but we found no significant relationship between chromosome length as a proxy for recombination rate and repeatability. Here, correlation was computed within species for orthogroups identified as significant in all 11 species through PicMin. Specifically, across 182 autosomes in ten species, discarding Hypothyris anastasia due to an absence of a chromosome-level reference assembly. the probability of an orthogroup being repeated did not change with chromosome length (SE = 0.050, p = 0.47; odds ratio 0.96, 95% CI 0.87–1.06). *Heliconius sara* came closest (log-odds per 10 Mb = −0.87 ± 0.41, p = 0.051; Spearman ρ = −0.50, p = 0.04) but did not survive correction for ten tests. The orthogroup-level analysis gave the same result. Averaged across species, repeated orthogroups lay on chromosomes of similar relative length to other orthogroups with median length percentile 0.58 vs 0.60; Wilcoxon W = 199,264, p = 0.62; 46 repeated of 8,358 orthogroups (S3 Fig).

### Functional characteristics of repeated candidates

Of the 8,358 tested orthogroups, 7,257 (87%) had a *Drosophila melanogaster* homologue, including 40 of the 46 repeated orthogroups (S3 Table). Seven of these 40 corresponded to uncharacterised *D. melanogaster* genes. For the nine orthogroups repeated in all species, the driving-gene annotation agreed with the orthogroup-wide annotation for seven, where the ‘driving gene’ was the gene with the strongest association in each significant orthogroup and species (see methods).

Repeated orthogroups were enriched for nine Molecular Function, three Cellular Component, and no Biological Process terms (FDR < 0.05; Fig 3; S4 Table), including transmembrane transport and endopeptidase activity. Repeated orthogroups included genes with functions in metabolism and transport, wing development, and neuronal development. The strongest enrichment was for serine-type endopeptidase activity (seven of 31 annotated genes, 18.3-fold, FDR = 6.4 × 10⁻⁶), driven by orthogroups annotated as *Try29F*, *betaTry*, *CG10472*, *CG5246*, *Fur2*, *Sp212* and *snk*, each repeated in 8–10 lineages. Related terms (serine-type peptidase, serine hydrolase, endopeptidase and peptidase activity) reflected the same genes, with *Ance* in addition. Weaker enrichments were found for FAD binding and iron ion binding, three genes each, including *AOX1* and *Glts*, and for sugar and carbohydrate transmembrane transporter activity (*sut4* and *pippin*, FDR = 0.036).

**Fig 3.**
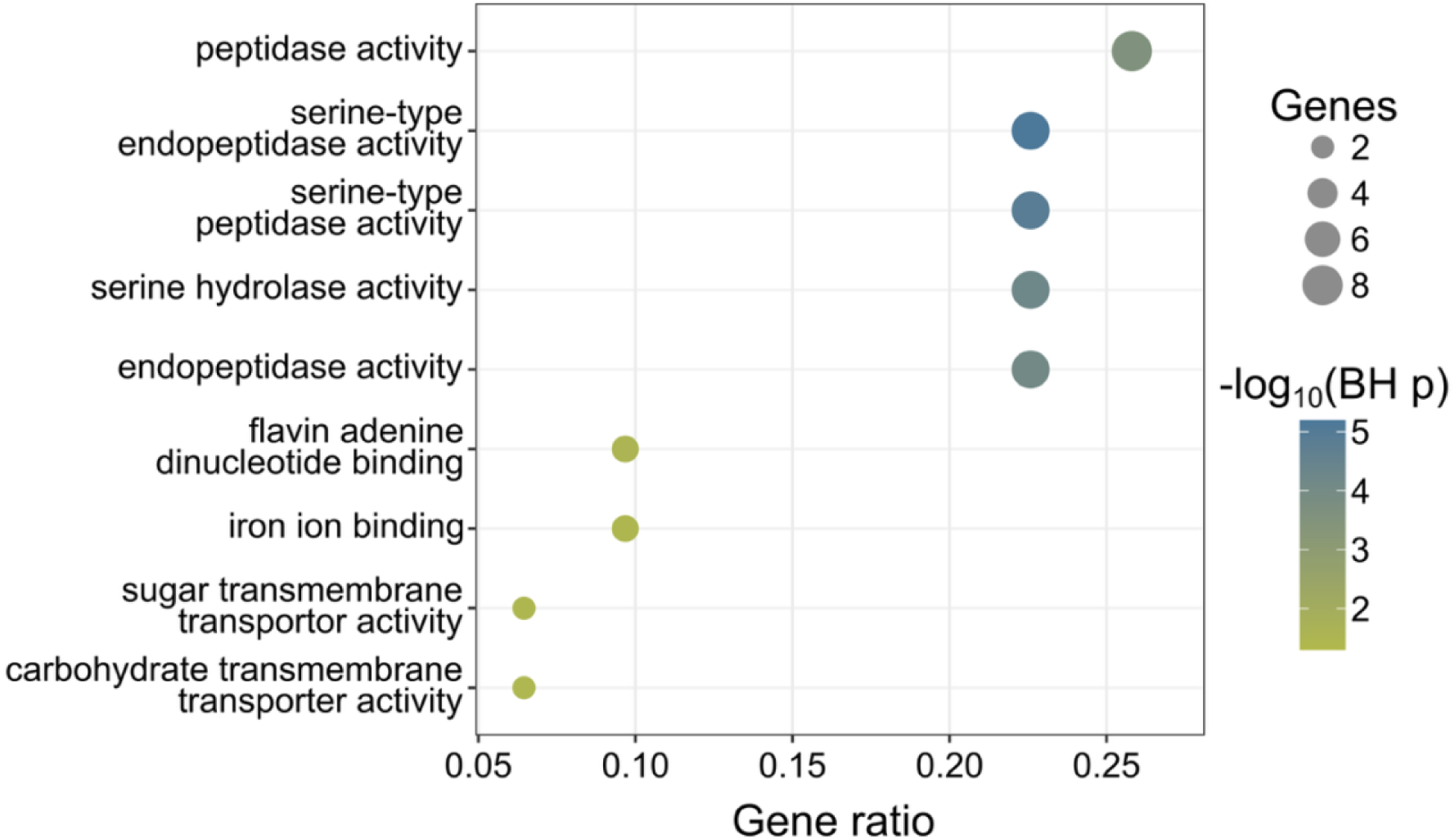
Repeatedly altitude-associated orthogroups are enriched for serine-protease activity. GO Molecular Function terms significantly enriched (BH < 0.05) among the *D. melanogaster* homologues of the 46 repeated orthogroups, tested against all tested orthogroups present in all 11 species. The x-axis is the gene ratio, the proportion of annotated repeated genes in each term. Dot size shows the number of enriched genes and colour is the BH-adjusted p-value.

### Expression breadth predicts repeatability

Seven of the nine orthogroups repeated in all 11 lineages were expressed mainly in a single tissue (Fig 4A). More generally, repeated orthogroups were more tissue-specific than other tested orthogroups (median τ 0.86 vs 0.69; Wilcoxon rank-sum test on orthogroup-level τ Z-scores, W = 284,924, p = 7.7 × 10⁻⁹, n = 8,343; Fig 4B). Expression breadth and network centrality were positively correlated (Spearman ρ = 0.14–0.40 across the four network measures; all p < 10⁻²⁹), as expected if broadly expressed genes are also more widely co-expressed. Of the 6,390 orthogroups with both expression and network scores, 28 were repeated. These were less broadly expressed than other tested orthogroups (Stouffer’s Z = −4.60, p = 2 × 10⁻⁶) and had lower degree, i.e. fewer co-expression partners (Z = −5.24, p = 8 × 10⁻⁸; Fig. 4C).

**Fig 4.**
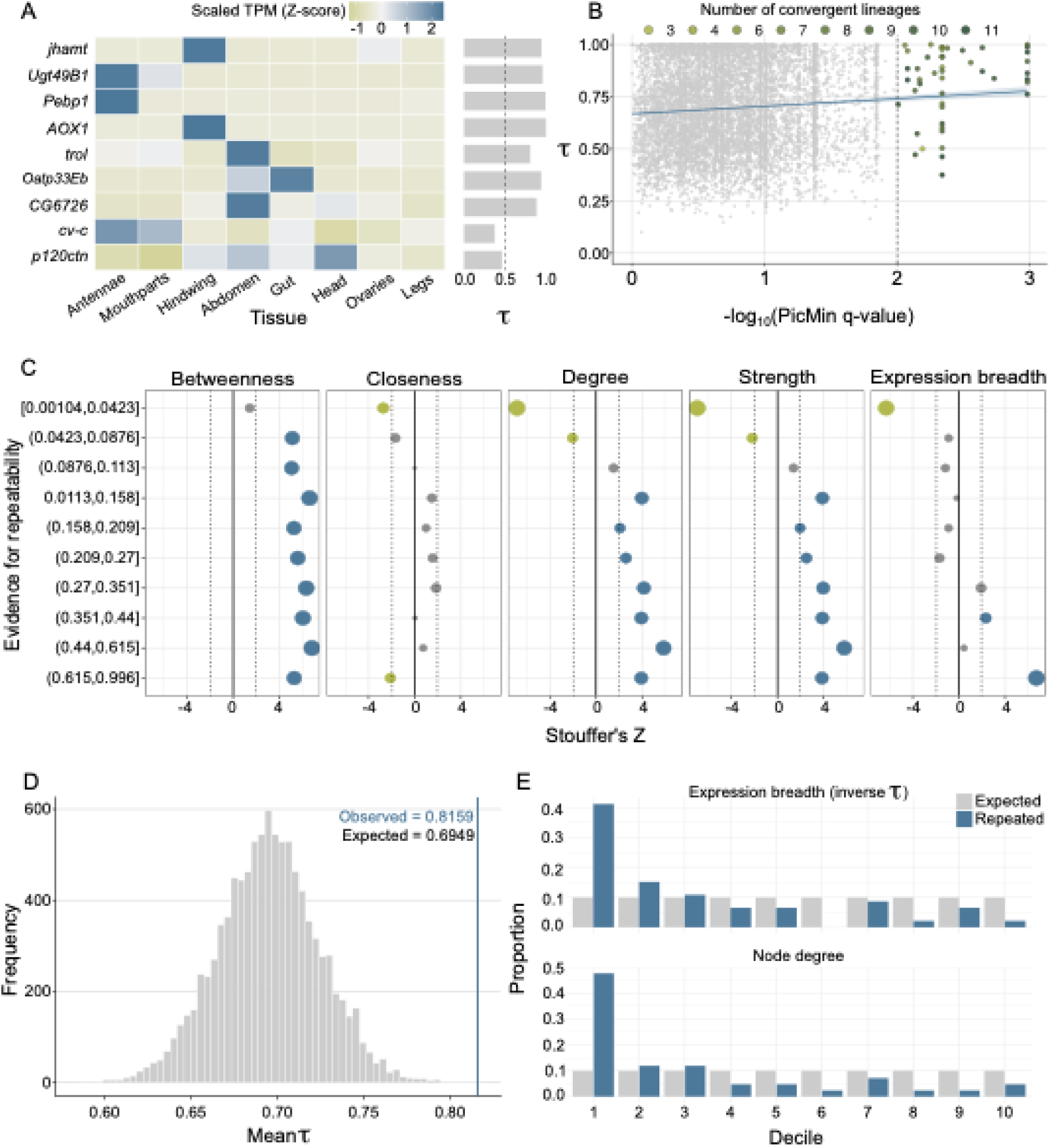
Pleiotropy constraints gene re-use. (A) Expression across eight tissues of the nine orthogroups repeated in all 11 lineages, labelled by their *D. melanogaster* homologue. Expression is mean TPM scaled per gene. Bars show tissue specificity (τ), with the dashed line at τ = 0.5. (B) τ against PicMin −log₁₀(q) for all tested orthogroups. Repeated orthogroups (q < 0.01, right of the dashed line) are coloured by the number of lineages. The line is a linear fit with its 95% CI. (C) Stouffer’s Z for network centrality (betweenness, closeness, degree, strength) and expression breadth across deciles of PicMin p-value. The top row is the strongest evidence for repeatability. Positive Z means more pleiotropic than expected. Dotted lines mark Z = ±1.96. Significant deviations are shown in blue (positive) or olive (negative), and others in grey. (D) Mean τ of 10,000 random sets of 46 orthogroups (grey) compared with the observed mean for repeated orthogroups (blue line). (E) Proportion of repeated orthogroups (blue) in each decile of expression breadth and node degree, compared with the 10% expected per decile (grey). Decile 1 is the least pleiotropic.

This network effect was largely independent of tissue specificity. Repeated orthogroups still had a lower degree after the part of degree explained by expression breadth was removed (Z = −4.19, p = 1 × 10⁻⁵). Logistic models including expression breadth gave the same result (n = 7,794 orthogroups, 42 repeated). Each standard-deviation increase in degree, or in strength, i.e., the summed weight of a gene’s connections, was associated with 60% lower odds of an orthogroup being repeated (odds ratio 0.40, 95% CI 0.28–0.57), and expression breadth retained a smaller independent effect (odds ratio 0.52, 95% CI 0.35–0.77, p < 0.001). Betweenness (how often a gene lies on the shortest paths between other genes) had a weaker negative effect in the logistic model (odds ratio 0.54, 95% CI 0.42–0.71) that was not apparent in the decile analysis. Closeness (how near a gene is to all others in the network) had no effect (odds ratio 1.12, 95% CI 0.85–1.48; n = 6,390, as closeness is defined only for connected genes). Linear models of −log₁₀ PicMin q across all orthogroups, which do not depend on the significance threshold, showed negative relationships with expression breadth, degree and strength (all p < 10⁻⁷), but not with betweenness (p = 0.09) or closeness (p = 0.28).

The mean τ of the 46 repeated orthogroups (0.82) exceeded that of all 10,000 random sets of the same size drawn from the tested background (null mean 0.69 ± 0.03; p < 10⁻⁴; Fig 4D). Repeated orthogroups were concentrated at the least pleiotropic end of both deciles: 31 of 46 (67%) fell in the three lowest deciles of expression breadth, compared with 13.8 expected by chance, including 19 (41%) in the lowest decile alone (4.6 expected), and about half were in the lowest decile of node degree (Fig 4E).

## Discussion

We found that altitude-associated genetic variation is repeatedly concentrated in the same orthogroups across 11 butterfly species from two clades that diverged ∼77 Ma. Combining within-species GWAS with PicMin, we identified nine orthogroups repeatedly associated with altitude across all 11 species, far more than expected by chance, and a further 37 across subsets of species. We also showed that pleiotropy, as measured through tissue specificity and gene co-expression networks, limits gene re-use as predicted by the cost-of-complexity theory.

### Orthogroup-level repeatability across deep evolutionary time

Despite the theoretical and empirical expectation that genetic repeatability declines with evolutionary divergence [23,65], we have shown the genetic basis of altitude adaptation is repeatable across clades that diverged ∼77 Ma, a timescale comparable to the divergence between humans and mice (∼87 Ma, [66]). Gene reuse declines across ∼0.02–18 million years of divergence in alpine Brassicaceae, largely due to shared standing and introgressed variation contributing less as lineages diverged [25]. Similarly, climate-associated genomic parallelism among *Timema* stick insects declined as both genomic and climatic similarity between species decreased [67]. Repeated lake-stream phenotypic divergence in threespine sticklebacks has also been shown to involve few shared quantitative trait loci (QTL) among independently derived populations [68]. This suggests even at comparatively shallow evolutionary scales, and despite the extensive gene reuse documented in other stickleback systems, repeatability may not always be the rule. Within this context, repeated association of the same orthogroups shown here is remarkable.

Our results complement those of Whiting et al. [27], who identified orthogroup-level repeated association with climatic variables across 25 plant species separated by ∼300 million years of evolution. While the 108 orthogroups are not directly comparable as Whiting et al. used a more permissive threshold (q < 0.5, compared with q < 0.01 here), both studies show that repeated recruitment of the same orthogroups in responses to similar environmental challenges is detectable across deep phylogenetic scales and different taxa.

Genomic associations with altitude identify candidate targets of spatially varying selection but do not on their own demonstrate local adaptation as gene-environment associations arising from demographic history are difficult to exclude entirely [50,69–71]. Such associations are not, however, expected to recur in the same orthogroups across independent lineages at this phylogenetic scale. Selection is therefore the most plausible explanation for the repeatedly associated loci, even though we did not directly test for selection within each species. Common-garden or reciprocal-transplant experiments linking candidate genotypes to altitude-associated phenotypes and fitness would also help [72]. Which orthogroups were most repeated also depended partly on how altitude was defined. We treat the continuous association analysis as primary because it uses every individual, includes all 11 species, and avoids arbitrary altitude cut-offs. Repeatability well above permutation expectations was detected under all three definitions.

Our results appear to contrast with those of Montejo-Kovacevich et al. [26]. They found that the same haplotypes were repeatedly differentiated across geographically independent transects within *He. erato* and *He. melpomene*, but little overlap between the two species, which was attributed to genetic redundancy in a polygenic response. The difference likely reflects how repeatability was measured. Their analysis required regions to show both differentiation between highland and lowland populations and signatures of selection, a more stringent criterion than our orthogroup-level association test. One of their candidates, the locomotor-associated gene *rugose*, was altitude-differentiated in both species, consistent with the axon-guidance and neuromuscular genes we found across species. The orthogroups identified here likely represent a repeatedly useful subset of a larger, mostly lineage-specific adaptive response. They do not imply that the full genetic architecture of altitude adaptation is conserved.

Even so, this repeated involvement of the same orthogroups does establish that the underlying adaptive variants share an evolutionary origin. Genetic repeatability can arise through independent mutations, repeated sorting of ancestral standing variation, or introgression of adaptive alleles between lineages [73]. Within Heliconiini, repeated high-altitude differentiation involves both standing variation and putative adaptive introgression from high-altitude specialists [26]. Membership of an orthogroup establishes common ancestry of the genes, not of their altitude-associated variants. Distinguishing these routes would require variant-level analyses, for example of haplotype relationships and local genealogies around repeatedly associated genes. Gene flow between Heliconiini and Ithomiini is, however, extremely unlikely. Repeated associations spanning both clades are therefore likely to reflect, at least in part, parallel, rather than collateral, evolution as defined by Stern [29].

### Recombination rate does not determine repeatability of altitude association

We found no evidence that orthogroups on shorter, and presumably more rapidly recombining, chromosomes were more likely to be used repeatedly in altitude adaptation, and the confidence interval excludes all but small effects of chromosome length in either direction. Recombination improves the efficiency of selection and reduces interference among linked sites [74,75], which could favour repeated adaptation in high-recombination regions. On the other hand, under migration-selection balance, locally adaptive alleles are expected to accumulate in regions of low recombination, where they are protected from being broken up by gene flow [76,77], a pattern seen across stickleback populations [78]. However, approximation of recombination rate from chromosome length is likely to be weaker in the Ithomiini clade, whose karyotypes have undergone extensive fusions and fissions, even between sister species [79–81], with fused chromosomes likely experiencing more than one crossover.

### Functional annotation results support known altitude-associated traits

The strongest functional signal among repeatedly associated orthogroups was the enrichment of serine proteases, including the trypsin *Try29F*,G *betaTry*, and the clip-domain protease *snake*. Serine proteases have two described roles in Lepidoptera. Trypsin- and chymotrypsin-like enzymes carry out most protein digestion in the larval gut [82] and clip-domain proteases form extracellular cascades leading to melanisation and immune responses [83,84]. Repeated altitude-associated enrichment of clip-domain proteases in eight lineages supports previous findings associating melanisation with altitude in Lepidoptera. Melanisation increases with elevation in *Pieris canidia* and *Colias meadii*, and darker individuals reach higher body temperatures and recover faster when basking [85–87]. However, this relationship is not universal [88]. Melanisation also covaries with behavioural, life-history, and immune traits [89,90]. Selection on these cascades may therefore act through immunity or pigmentation rather than thermoregulation.

Weaker enrichment of sugar transporters (*sut4*, *pippin*) and of iron- and FAD-binding proteins (e.g. *AOX1*, *Glts*), each based on only two or three genes, is consistent with metabolic adaptation at altitude. Genes involved in energy metabolism and hypoxia responses show signatures of positive selection in high-altitude *Gynaephora* moths [91,92]. Although these annotations do not show adaptation to cold or hypoxia directly, they suggest that metabolic processes may be a recurrent target of altitude-associated selection.

These interpretations remain tentative. Annotation relies on homology to *D. melanogaster* across the deep divergence between Lepidoptera and Diptera. Seven of the repeated orthogroups correspond to uncharacterised genes, and six have no detectable homologue. Serine proteases form large, rapidly evolving families that are often expanded in Lepidoptera, and gene-family dynamics may contribute to their repeated detection, despite the paralogue correction. Functional or phenotypic validation will be needed to link these genes to altitude adaptation.

### Pleiotropy constrains repeatability

Whether pleiotropy promotes or constrains genetic repeatability is not straightforward. On one hand, more pleiotropic genes may be favoured as targets of repeated adaptation as mutations of larger effect are expected to establish more readily under migration-selection balance, and genes affecting multiple traits can provide larger targets for selection [76,93]. On the other hand, the ‘cost of complexity’ hypothesis predicts that mutations in highly pleiotropic genes are more likely to have deleterious effects on other traits, potentially constraining their contribution to repeated adaptation [35,41]. Under the latter hypothesis, genes with narrower functional roles, including more tissue-specific expression, should be more accessible targets for repeated positive selection [94]. Our results support the latter expectation with re-used genes showing less pleiotropy compared to all tested genes. More repeatedly recruited genes are expressed in fewer tissues and are less central in the *He. melpomene* co-expression network, matching the observation that hotspots of repeated evolution are often genes or mutations that change phenotype while minimising pleiotropy [41]. Highly connected genes in co-expression networks are under stronger purifying selection in several plants [49,95,96], consistent with central genes being more constrained and less available for re-use.

Our results contrast with two recent studies. Across 25 plant species, orthogroups with stronger evidence of repeated local adaptation to climate showed greater network centrality and broader expression [27], and in sticklebacks, genomic regions used repeatedly in freshwater adaptation contained more pleiotropic genes [38].

Differences in evolutionary timescale, in the selective environment, and in the method used to quantify pleiotropy, i.e., a network built from our own samples after removing tissue effects, versus reference networks across many conditions may all contribute to this contradiction, and comparing these systems directly would help resolve when pleiotropy constrains or facilitates repeated adaptation. Further, these contrasting results suggest there may be no universal relationship between pleiotropy and genetic repeatability, and that its effect on direction (whether it constraints or drives) and magnitude (how much it constraints or drives) may depend on other dimensions of genome architecture.

Additionally, pleiotropy was measured in a single reference species and applied to orthologues in all species, which assumes that expression breadth and network position are broadly conserved. τ reflects breadth across the eight tissues sampled. Weakly expressed genes tend to have noisier expression and therefore fewer strong correlations, and part of the network effect could reflect expression level. Finally, only 28 repeated orthogroups had scores for both measures, and around a quarter of tested orthogroups lacked scores because their *He. melpomene* genes were weakly expressed, so the results apply to expressed genes.

The tissues in which the most consistently repeated orthogroups are expressed (antennae, wings, abdomen and gut) suggest sensory, flight-related and digestive functions as recurring targets of altitude adaptation. The gut-specific expression of some repeated orthogroups supports the repeated enrichment of serine proteases which could reflect altitude-linked changes in host plant composition and larval diet.

### Concluding remarks

Using members of the Heliconiini and Ithomiini clades as natural replicates, we tested the repeatability of evolution across ∼77 million years. We found repeated genetic associations with altitude across all 11 species, identified putative functions of the gene families involved, and established a negative relationship between pleiotropy and repeatability in this system. Further work is needed to determine the phenotypic and fitness consequences of this repeatability. Disentangling the features of altitudinal gradients, such as temperature and atmospheric pressure, will help predict how these species respond to environmental stressors such as climate change, which impose selective pressures similar to those of altitudinal gradients.

Overall, replaying the tape of life does indeed lead to similar genetic solutions.

## Materials and Methods

All non-genomics analyses were carried out in R v.4.4 [97].

### Dataset compilation, DNA extraction, and sequencing

We compiled 24 published [22,26,79,98–113] and unpublished [Seixas et al. (in prep), Näsvall et al. (accepted)] whole-genome sequencing (WGS) datasets covering four Heliconiini and seven Ithomiini species (n = 1,634; S1 Table). We added short-read data for 138 individuals sequenced here for the first time, from the collection at the Wellcome Sanger Institute (Hinxton, UK), bringing the total to 1,760. These individuals had been stored at −80°C in ethanol, in DMSO or flash-frozen. DNA was extracted at the Department of Zoology, University of Cambridge (Cambridge, UK). We used a 1 mm fillet of thorax tissue and a bead-based protocol adapted from Kučka and Chan [114], with all volumes halved. DNA was quantified with the Quant-iT PicoGreen dsDNA Kit. Standard Illumina library preparation was done at the Genomics Platform of the Wellcome Sanger Institute, and 150 bp paired-end reads were generated on an Illumina NovaSeq X 25B lane (PCR-based libraries) [115–117].

### Genome annotation, orthology assignment, and tree reconstruction

Gene models for each species were predicted *ab initio* with Helixer v0.3.6 [118], a deep-learning annotation tool, using the invertebrate model on each species’ reference assembly. Orthogroups, defined as sets of homologous genes, including orthologues and paralogues, descended from a single gene in the last common ancestor, were inferred across all 11 species with OrthoFinder v3.1.5 [119]. Only orthogroups represented in all 11 species were retained for the repeatability analysis.

A maximum-likelihood species tree was inferred from OrthoFinder’s single-copy orthologue alignments and was time-calibrated with ape::chronos() [120], under a relaxed clock, using three calibration points from TimeTree [66]: the Heliconiini–Ithomiini split (77 Ma), the Ithomiini crown (24.14 Ma), and the Heliconiini crown (11.55 Ma). The tree was visualised with ggtree [121].

### Alignment, filtering, and variant calling

Raw paired-end FASTQ files were obtained from NCBI SRA and EMBL-ENA databases, collaborators, and the newly sequenced individuals. All samples were processed with a Snakemake v9.19.0 [122] adaptation of the RepAdapt single nucleotide polymorphism (SNP) calling pipeline [27], a standardised workflow developed by the [RepAdapt consortium](https://github.com/RepAdapt) for studying repeated adaptation across eukaryotic lineages.

Raw reads were trimmed with fastp v0.20.1 [123] and aligned to each species’ reference assembly with BWA-MEM v0.7.17, using the most contiguous assembly where several were available. Alignments were sorted and indexed with samtools v1.16.1 [124], and PCR duplicates were marked and removed using Picard v2.26.3 [125]. Indels were realigned with GATK v3.8 RealignerTargetCreator and IndelRealigner [126]. Alignment quality metrics, including alignment summary statistics, insert size distributions, and genome-wide coverage, were collected using Picard.

Genotypes were called per scaffold with bcftools mpileup v1.16 [124] with a minimum mapping quality of 5 and indel calling disabled. Monomorphic sites and sites with mean mapping quality below 30 were excluded, and scaffold VCFs were concatenated with bcftools. Individuals with mean genome-wide coverage below 5× were removed. Per species, sites were retained with vcftools if they had a minor allele frequency of at least 1%, at most 25% missing genotypes, a site quality score of at least 30, and a mean depth between one fifth and five times the genome-wide mean depth. Per-genotype depth was filtered with the same thresholds. Genotypes were phased and imputed with BEAGLE 5.5 [127,128] without a reference panel and scaffold by scaffold. The outputs were concatenated using bcftools.

### Genotype-altitude associations

We conducted genome-wide association studies (GWAS) using GEMMA v.0.98.5 [129] on per-species imputed VCFs. We implemented a linear mixed model with a centred kinship matrix to control for population structure and relatedness. Where altitude was not recorded, it was obtained from sampling coordinates with elevatr v0.99.0 [130]. Our primary analysis treated altitude as a continuous variable. This uses all individuals, includes all 11 species, and avoids arbitrary thresholds. No additional covariates were included, as altitude is itself the primary axis of population structure in this dataset and including principal components risks removing genuine altitude-associated signal. We also treated altitude as categorical using relative per-species thresholds (lowest vs highest quartile). Results of categorical analyses are presented in supplementary materials.

### Quantifying repeatability

Genic SNPs were identified as those overlapping gene models. We used bedtools intersect v.2.27.1 [131] to match SNPs against species-specific gene annotation BED files derived from Helixer gene models. Gene models produced by Helixer also include and predict intron regions, though only SNPs overlapping with annotated gene bodies were retained. Empirical p-values (ep-values) were computed genome-wide within each species, describing the rank of each gene’s signal relative to all tested genes. Repeatability was tested with PicMin [64] which asks whether association statistics for an orthogroup are consistently high in multiple lineages relative to each species’ genome-wide distribution. Ep-values describe the rank of a gene’s signal within its species, and they were compared across species within each orthogroup. For each orthogroup, ep-values were ordered and the probability of each order statistic under the null was calculated from its marginal distribution. Because these probabilities are correlated, they were combined with PicMin’s empirical Tippett procedure. Its dependency structure was obtained from 10,000 simulated sets of ep-values under a null in which at most one lineage shows adaptation, and the null distribution was generated from 1,000,000 replicates. The order statistic with the strongest departure from the null indicates the number of lineages contributing to repeatability. We tested the orthogroups represented in all 11 species and assessed significance with a Benjamini–Hochberg false discovery rate (FDR) of 0.01. We refer to orthogroups passing this threshold as significant orthogroups.

Gene duplication events preceding or proceeding speciation can lead to orthogroups containing paralogues [132]. Hence, where an orthogroup contained multiple paralogues, we applied a Dunn–Šidák correction across them, and the gene with the lowest corrected p-value was taken as the driving gene. Driving genes, those with the strongest association within each orthogroup, were used for functional annotation. To estimate the number of orthogroups expected to be significant by chance, we permuted the ep-value matrix 1,000 times. Each permutation shuffled values independently within each species, breaking cross-species correlations while preserving each species’ distribution. PicMin was run on each permuted matrix with identical settings, and an FDR of 0.01 was applied.

### Chromosome length as a proxy for recombination rate

Lepidoptera experience approximately one crossover event per chromosome per male meiosis, with shorter chromosomes expected to have a higher recombination rate per megabase [133]. We used chromosome length as a proxy for recombination rate, as previously done in *Heliconius* [134]. We used the ten species with chromosome-level assemblies and excluded *Hy. anastasia* due to the absence of a chromosome level assembly. Chromosome lengths were taken from the assembly index files, joining scaffolds into chromosomes where assemblies split, and excluding unplaced scaffolds, contigs, and the mitochondrial genome.

For each autosome carrying at least ten tested orthogroups, we modelled the proportion of orthogroups identified as repeated by PicMin [64] against chromosome length using quasibinomial generalised linear models, first within each species and then across all species with species as a fixed effect and length standardised within species. We compared repeated and non-repeated orthogroups with a two-sided Wilcoxon rank-sum test.

### Functional annotation and gene ontology analysis

We annotated orthogroups gene using their closest *Drosophila melanogaster* homologues. Each species’ proteome, the OrthoFinder input, was searched against the *D. melanogaster* proteome (FlyBase release r6.03 [135]) using DIAMOND blastp v.2.2.9 (--sensitive, e-value < 10⁻⁵ [136]). Each protein was assigned the *D. melanogaster* gene of its highest scoring hit. For each orthogroup, we took the best-scoring member in each species and assigned the *D. melanogaster* gene supported by the most species. For repeated orthogroups with PicMin driving genes, i.e., the most strongly associated gene in each species, we used the *D. melanogaster* gene aligned with the most driving genes. Gene names and descriptions were taken from FlyBase and NCBI Gene.

We tested whether the repeatedly reused genes were enriched for Gene Ontology (GO) Biological Process, Molecular Function, and Cellular Component terms using clusterProfiler v.4.18.4 [137] with org.Dm.eg.db v.3.22.0. We used the tested orthogroups present in all 11 species as the background to ensure enrichment reflects repeated association with altitude rather than the gene content of conserved orthogroups. Terms containing 10-500 background genes were tested with one-sided hypergeometric tests, and p-values were corrected using the Benjamini–Hochberg method (FDR < 0.05).

### Tissue specificity and co-expression network centrality

We used two expression-based proxies for pleiotropy: tissue specificity (τ) and centrality in a gene co-expression network [27,47,48]. Both were estimated from RNA-seq data for *Heliconius melpomene* covering eight tissues (S2 Table): antennae, mouthparts, head, legs, hindwing, abdomen, gut and ovaries, with sex and developmental stage recorded for each library [98,138–145]. We calculated τ values per gene as:

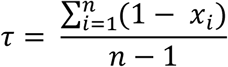

Where, for the *i^t^*^ℎ^ gene, *x_i_* is the mean TPM (transcripts per million, a measure of expression) for a given organism part, divided by the maximum mean TPM across all tissue types (n) for which expression data is available [46]. Here, we use ‘organism part’ instead of tissue type due to the resolution of the data available. *τ* ranges from zero, ubiquitous expression, to one, tissue-specific expression, providing a continuous measure of expression breadth. Raw RNA-seq reads were quantified against the *He. melpomene* transcriptome using Salmon v.1.11.4 [146], and transcript-level counts were imported and summarised to gene level using tximport v.1.38.2 [147].

Genes with TPM ≥ 1 in at least 10% of samples and non-zero variance were retained (12,965 genes), and expression was log2(TPM + 1) transformed. To prevent the network from reflecting shared tissue-specific on/off patterns, which would make connectivity largely redundant with tissue specificity, we regressed out tissue, sex and developmental stage with a linear model and used the residuals. Pearson correlations between all pairs of genes were Fisher Z-transformed and standardised across all gene pairs with mean of 0.172 and SD = 0.29 to give co-expression Z-scores. Gene pairs with Z ≥ 2.333 (nominally the top 1% under normality) were connected by an edge weighted by Z, giving 2,195,050 connected pairs (2.6% of all possible pairs). For each gene we calculated degree (number of co-expression partners), strength (sum of edge weights), and exact betweenness and closeness, using weighted shortest paths with edge length 1/Z, in igraph v.2.3.4 [148]. This approach follows Whiting et al. 2024 [27], which used reference co-expression Z-scores from ATTED-II. Given no equivalent resource exists for Heliconiini and Ithomiini we built the network from our own samples. For each measure, gene scores were converted to empirical p-values by rank in the direction of greater pleiotropy (broader expression, i.e. lower τ, or higher centrality). We took the minimum p-value within each orthogroup, applied a Dunn–Šidák correction for the number of *He. melpomene* genes in the orthogroup, re-ranked the corrected values empirically and converted them to Z-scores, so that positive values indicate greater pleiotropy than expected.

We compared pleiotropy between repeated orthogroups and all other tested orthogroups using Wilcoxon rank-sum tests, Stouffer’s combined Z across deciles of PicMin evidence, a permutation test of mean τ with 10,000 random sets of orthogroups of the same size as the repeated set, logistic regression of repeated status on standardised expression breadth with each network measure fitted alone and jointly, and linear regression of −log10 PicMin q on the same predictors. To test whether network centrality explains repeatability independently of expression breadth, we decidualised each score on the other with loess and repeated the Stouffer analysis.

## Supporting information

SuppTables

SuppFigs

## Acknowledgements

We thank Eva van der Heijden, Joe Hanly, Krista Pipho, Paul Jay, and Luca Livraghi for providing data, metadata, and input on analyses. We are thankful to Mara Lawniczak and Sean Stankowski for feedback on analyses, Gabriela Montejo-Kovacevich and Nicola Nadeau for the work that laid the foundation for this study, and all members of the Insect Evolution and Genomics Group at Cambridge for feedback and advice on analyses. We are grateful to all collaborators and fieldworkers for collection and maintenance of the butterflies sequenced in this project. This work was performed using resources provided by the Cambridge Service for Data Driven Discovery (CSD3) operated by the University of Cambridge Research Computing Service (www.csd3.cam.ac.uk). JIM acknowledges the funding provided by the Royal Society University Research Fellowship and the Wellcome Sanger Institute. SS and CDJ were supported by UKRI Grant 2955.

## Author Contributions

**SS.** Data curation, Formal analysis, Investigation, Methodology, Software, Visualisation, Writing – original draft, Writing — review & editing **HLN.** Supervision, Project administration, Methodology, Writing — review & editing, Conceptualisation **PASC, CNB, GL, IAW, KN, NRM, FAS, MJ.** Resources, Writing – review & editing **KD, ME.** Resources, Funding acquisition, Writing – review & editing **JIM.** Resources, Conceptualisation, Funding acquisition, Writing – review & editing **CDJ.** Conceptualisation, Funding acquisition, Methodology, Project administration, Supervision, Writing – review & editing.

## Supporting information

**S1 Fig.** Intra-specific association with altitude is detected in all but two species.

**S2 Fig.** Repeatedly associated orthogroups are scattered across the genome in all species.

**S3 Fig.** Recombination rate does not predict repeatability in this system.

**S1 Table.** Sample metadata and accessions.

**S2 Table.** RNA sequencing metadata and accessions.

**S3 Table.** Functional annotation results for repeated orthogroups in a minimum of two species.

**S4 Table.** Detected Molecular Function GO terms across species.

## References

1. Lenormand T, Roze D, Rousset F. Stochasticity in evolution. Trends Ecol Evol. 2009;24: 157–165. doi:10.1016/j.tree.2008.09.014

2. Blount ZD, Lenski RE, Losos JB. Contingency and determinism in evolution: Replaying life’s tape. Science (1979). 2018;362. doi:10.1126/science.aam5979

3. Wright S. The roles of mutation, inbreeding, crossbreeding, and selection in evolution. 1932; 355–366.

4. Orr HA. Fitness and its role in evolutionary genetics. Nat Rev Genet. 2009;10: 531–539. doi:10.1038/nrg2603

5. Felsenstein J. Phylogenies and the Comparative Method. Am Nat. 1985;125: 1–15.

6. Losos JB. CONVERGENCE, ADAPTATION, AND CONSTRAINT. Evolution (N Y). 2011;65: 1827–1840. doi:10.1111/j.1558-5646.2011.01289.x

7. Travisano M, Mongold JA, Bennett AF, Lenski RE. Experimental Tests of the Roles of Adaptation, Chance, and History in Evolution. Science (1979). 1995;267: 87–90.

8. Beatty J, Carrera I. When What Had to Happen Was Not Bound to Happen: History, Chance, Narrative, Evolution. Journal of the Philosophy of History. 2011;5: 471–495. doi:10.1163/187226311X599916

9. Gould S Jay. Wonderful life : the Burgess Shale and the nature of history. Norton; 1989.

10. Behringer MG, Hall DW. The repeatability of genome-wide mutation rate and spectrum estimates. Curr Genet. 2016;62: 507–512. doi:10.1007/s00294-016-0573-7

11. Li J, Zhang J. Repeatability of gene expression evolution in experimental environmental adaptation. Nat Commun. 2026;17: 2036. doi:10.1038/s41467-026-68838-x

12. Rêgo A, Baur J, Girard-Tercieux C, de la Paz Celorio-Mancera M, Stelkens R, Berger D. Repeatability of evolution and genomic predictions of temperature adaptation in seed beetles. Nat Ecol Evol. 2025;9: 1061–1074. doi:10.1038/s41559-025-02716-5

13. Zhang J. Neutral Theory and Phenotypic Evolution. Mol Biol Evol. 2018;35: 1327–1331. doi:10.1093/molbev/msy065

14. James ME, Wilkinson MJ, Bernal DM, Liu H, North HL, Engelstädter J, et al. Phenotypic and genotypic parallel evolution in parapatric ecotypes of *Senecio*. Evolution (N Y). 2021;75: 3115–3131. doi:10.1111/evo.14387

15. Dudley Robert. The biomechanics of insect flight : form, function, evolution. Princeton University Press; 2002.

16. Jetz W, Thomas GH, Joy JB, Hartmann K, Mooers AO. The global diversity of birds in space and time. Nature. 2012;491: 444–448. doi:10.1038/nature11631

17. Shi JJ, Rabosky DL. Speciation dynamics during the global radiation of extant bats. Evolution (N Y). 2015;69: 1528–1545. doi:10.1111/evo.12681

18. Chin DD, Lentink D. Flapping wing aerodynamics: from insects to vertebrates. Journal of Experimental Biology. 2016;219: 920–932. doi:10.1242/jeb.042317

19. Gross JB, Borowsky R, Tabin CJ. A Novel Role for Mc1r in the Parallel Evolution of Depigmentation in Independent Populations of the Cavefish Astyanax mexicanus. PLoS Genet. 2009;5: e1000326. doi:10.1371/journal.pgen.1000326

20. Livraghi L, Hanly JJ, Evans E, Wright CJ, Loh LS, Mazo-Vargas A, et al. A long noncoding RNA at the *cortex* locus controls adaptive coloration in butterflies. Proceedings of the National Academy of Sciences. 2024;121. doi:10.1073/pnas.2403326121

21. Barber JR, Plotkin D, Rubin JJ, Homziak NT, Leavell BC, Houlihan PR, et al. Anti-bat ultrasound production in moths is globally and phylogenetically widespread. Proceedings of the National Academy of Sciences. 2022;119. doi:10.1073/pnas.2117485119

22. Ben Chehida Y, van der Heijden ESM, Page E, Salazar C PA, Rosser N, Córdova KGG, et al. Genetic parallelism underpins convergent mimicry coloration in Lepidoptera across 120 million years of evolution. PLoS Biol. 2026;24: e3003742. doi:10.1371/journal.pbio.3003742

23. Conte GL, Arnegard ME, Peichel CL, Schluter D. The probability of genetic parallelism and convergence in natural populations. Proceedings of the Royal Society B: Biological Sciences. 2012;279: 5039–5047. doi:10.1098/rspb.2012.2146

24. Magalhaes IS, Whiting JR, D’Agostino D, Hohenlohe PA, Mahmud M, Bell MA, et al. Intercontinental genomic parallelism in multiple three-spined stickleback adaptive radiations. Nat Ecol Evol. 2020;5: 251–261. doi:10.1038/s41559-020-01341-8

25. Bohutínská M, Vlček J, Yair S, Laenen B, Konečná V, Fracassetti M, et al. Genomic basis of parallel adaptation varies with divergence in *Arabidopsis* and its relatives. Proceedings of the National Academy of Sciences. 2021;118. doi:10.1073/pnas.2022713118

26. Montejo-Kovacevich G, Meier JI, Bacquet CN, Warren IA, Chan YF, Kucka M, et al. Repeated genetic adaptation to altitude in two tropical butterflies. Nat Commun. 2022;13. doi:10.1038/s41467-022-32316-x

27. Whiting JR, Booker TR, Rougeux C, Lind BM, Singh P, Lu M, et al. The genetic architecture of repeated local adaptation to climate in distantly related plants. Nat Ecol Evol. 2024;8: 1933–1947. doi:10.1038/s41559-024-02514-5

28. Storz JF. Causes of molecular convergence and parallelism in protein evolution. Nat Rev Genet. 2016;17: 239–250. doi:10.1038/nrg.2016.11

29. Stern DL. The genetic causes of convergent evolution. Nat Rev Genet. 2013;14: 751–764. doi:10.1038/nrg3483

30. Barghi N, Hermisson J, Schlötterer C. Polygenic adaptation: a unifying framework to understand positive selection. Nat Rev Genet. 2020;21: 769– 781. doi:10.1038/s41576-020-0250-z

31. Soudi S, Jahani M, Todesco M, Owens GL, Bercovich N, Rieseberg LH, et al. Repeatability of adaptation in sunflowers reveals that genomic regions harbouring inversions also drive adaptation in species lacking an inversion. Elife. 2023;12. doi:10.7554/eLife.88604

32. Nowak MA, Boerlijst MC, Cooke J, Smith JM. Evolution of genetic redundancy. Nature. 1997;388: 167–171. doi:10.1038/40618

33. Stearns FW. One Hundred Years of Pleiotropy: A Retrospective. Genetics. 2010;186: 767–773. doi:10.1534/genetics.110.122549

34. Fisher RA. The genetical theory of natural selection. Oxford, UK: Oxford University Press; 1930.

35. Orr HA. Adaptation and the Cost of Complexity. Evolution (N Y). 2000;54: 13– 20.

36. Bomblies K, Peichel CL. Genetics of adaptation. Proceedings of the National Academy of Sciences. 2022;119. doi:10.1073/pnas.2122152119

37. Hämälä T, Gorton AJ, Moeller DA, Tiffin P. Pleiotropy facilitates local adaptation to distant optima in common ragweed (Ambrosia artemisiifolia). PLoS Genet. 2020;16: e1008707. doi:10.1371/journal.pgen.1008707

38. Rennison DJ, Peichel CL. Pleiotropy facilitates parallel adaptation in sticklebacks. Mol Ecol. 2022;31: 1476–1486. doi:10.1111/mec.16335

39. Wagner GP, Zhang J. The pleiotropic structure of the genotype–phenotype map: the evolvability of complex organisms. Nat Rev Genet. 2011;12: 204– 213. doi:10.1038/nrg2949

40. Mundy NI. A window on the genetics of evolution: *MC1R* and plumage colouration in birds. Proceedings of the Royal Society B: Biological Sciences. 2005;272: 1633–1640. doi:10.1098/rspb.2005.3107

41. Stern DL, Orgogozo V. The loci of evolution: how predictable is genetic evolution? Evolution (N Y). 2008;62: 2155–2177. doi:10.1111/j.1558-5646.2008.00450.x

42. Schaid DJ, Tong X, Larrabee B, Kennedy RB, Poland GA, Sinnwell JP. Statistical Methods for Testing Genetic Pleiotropy. Genetics. 2016;204: 483– 497. doi:10.1534/genetics.116.189308

43. Lutz SM, Fingerlin TE, Hokanson JE, Lange C. A general approach to testing for pleiotropy with rare and common variants. Genet Epidemiol. 2017;41: 163– 170. doi:10.1002/gepi.22011

44. Tyler AL, Crawford DC, Pendergrass SA. The detection and characterization of pleiotropy: discovery, progress, and promise. Brief Bioinform. 2016;17: 13–22. doi:10.1093/bib/bbv050

45. Watanabe K, Stringer S, Frei O, Umićević Mirkov M, de Leeuw C, Polderman TJC, et al. A global overview of pleiotropy and genetic architecture in complex traits. Nat Genet. 2019;51: 1339–1348. doi:10.1038/s41588-019-0481-0

46. Yanai I, Benjamin H, Shmoish M, Chalifa-Caspi V, Shklar M, Ophir R, et al. Genome-wide midrange transcription profiles reveal expression level relationships in human tissue specification. Bioinformatics. 2005;21: 650–659. doi:10.1093/bioinformatics/bti042

47. Josephs EB, Wright SI, Stinchcombe JR, Schoen DJ. The Relationship between Selection, Network Connectivity, and Regulatory Variation within a Population of Capsella grandiflora. Genome Biol Evol. 2017;9: 1099–1109. doi:10.1093/gbe/evx068

48. Mähler N, Wang J, Terebieniec BK, Ingvarsson PK, Street NR, Hvidsten TR. Gene co-expression network connectivity is an important determinant of selective constraint. PLoS Genet. 2017;13: e1006402. doi:10.1371/journal.pgen.1006402

49. Masalia RR, Bewick AJ, Burke JM. Connectivity in gene coexpression networks negatively correlates with rates of molecular evolution in flowering plants. PLoS One. 2017;12: e0182289. doi:10.1371/journal.pone.0182289

50. Kawecki TJ, Ebert D. Conceptual issues in local adaptation. Ecology Letters. 2004. pp. 1225–1241. doi:10.1111/j.1461-0248.2004.00684.x

51. Storz JF. High-Altitude Adaptation: Mechanistic Insights from Integrated Genomics and Physiology. Mol Biol Evol. 2021;38: 2677–2691. doi:10.1093/molbev/msab064

52. Montejo-Kovacevich G, Martin SH, Meier JI, Bacquet CN, Monllor M, Jiggins CD, et al. Microclimate buffering and thermal tolerance across elevations in a tropical butterfly. Journal of Experimental Biology. 2020. doi:10.1242/jeb.220426

53. Gardner AS, Li R, Jones J, Rogers R, Townsend M, Rodríguez-Muñoz R, et al. Behavioural thermoregulation compensates for changes in solar insolation in a wild insect. Anim Behav. 2024;218: 229–238. doi:10.1016/j.anbehav.2024.10.015

54. Senior RA. Hot and bothered: The role of behaviour and microclimates in buffering species from rising temperatures. Journal of Animal Ecology. 2020;89: 2392–2396. doi:10.1111/1365-2656.13363

55. Ashe-Jepson E. Butterflies with low thermoregulatory capacity show greatest upwards range shifts along an elevational gradient. Commun Biol. 2026;9. doi:10.1038/s42003-026-10534-z

56. Ashe-Jepson E, Arizala Cobo S, Basset Y, Bladon AJ, Kleckova I, Laird-Hopkins BC, et al. Tropical butterflies use thermal buffering and thermal tolerance as alternative strategies to cope with temperature increase. Journal of Animal Ecology. 2023;92: 1759–1770. doi:10.1111/1365-2656.13970

57. Stark C, Bautista-Leung T, Siegfried J, Herschlag D. Systematic investigation of the link between enzyme catalysis and cold adaptation. Elife. 2022;11. doi:10.7554/eLife.72884

58. Pinney MM, Mokhtari DA, Akiva E, Yabukarski F, Sanchez DM, Liang R, et al. Parallel molecular mechanisms for enzyme temperature adaptation. Science (1979). 2021;371. doi:10.1126/science.aay2784

59. Kozak KM, Wahlberg N, Neild AFE, Dasmahapatra KK, Mallet J, Jiggins CD. Multilocus Species Trees Show the Recent Adaptive Radiation of the Mimetic Heliconius Butterflies. Syst Biol. 2015;64: 505–524. doi:10.1093/sysbio/syv007

60. Cicconardi F, Milanetti E, Pinheiro de Castro EC, Mazo-Vargas A, Van Belleghem SM, Ruggieri AA, et al. Evolutionary dynamics of genome size and content during the adaptive radiation of Heliconiini butterflies. Nat Commun. 2023;14: 5620. doi:10.1038/s41467-023-41412-5

61. Kawahara AY, Storer C, Carvalho APS, Plotkin DM, Condamine FL, Braga MP, et al. A global phylogeny of butterflies reveals their evolutionary history, ancestral hosts and biogeographic origins. Nat Ecol Evol. 2023;7: 903–913. doi:10.1038/s41559-023-02041-9

62. Chazot N, Willmott KR, Condamine FL, De-Silva DL, Freitas AVL, Lamas G, et al. Into the Andes: multiple independent colonizations drive montane diversity in the Neotropical clearwing butterflies Godyridina. Mol Ecol. 2016;25: 5765– 5784. doi:10.1111/mec.13773

63. De-Silva DL, Mota LL, Chazot N, Mallarino R, Silva-Brandão KL, Piñerez LMG, et al. North Andean origin and diversification of the largest ithomiine butterfly genus. Sci Rep. 2017;7: 45966. doi:10.1038/srep45966

64. Booker TR, Yeaman S, Whitlock MC. Using genome scans to identify genes used repeatedly for adaptation. Evolution (N Y). 2023;77: 801–811. doi:10.1093/evolut/qpac063

65. Bohutínská M, Peichel CL. Divergence time shapes gene reuse during repeated adaptation. Trends Ecol Evol. 2024;39: 396–407. doi:10.1016/j.tree.2023.11.007

66. Kumar S, Stecher G, Suleski M, Hedges SB. TimeTree: A Resource for Timelines, Timetrees, and Divergence Times. Mol Biol Evol. 2017;34: 1812– 1819. doi:10.1093/molbev/msx116

67. Chaturvedi S, Gompert Z, Feder JL, Osborne OG, Muschick M, Riesch R, et al. Climatic similarity and genomic background shape the extent of parallel adaptation in Timema stick insects. Nat Ecol Evol. 2022;6: 1952–1964. doi:10.1038/s41559-022-01909-6

68. Poore HA, Stuart YE, Rennison DJ, Roesti M, Hendry AP, Bolnick DI, et al. Repeated genetic divergence plays a minor role in repeated phenotypic divergence of lake-stream stickleback. Evolution (N Y). 2023;77: 110–122. doi:10.1093/evolut/qpac025

69. Savolainen O, Lascoux M, Merilä J. Ecological genomics of local adaptation. Nature Reviews Genetics. 2013. pp. 807–820. doi:10.1038/nrg3522

70. Rellstab C, Gugerli F, Eckert AJ, Hancock AM, Holderegger R. A practical guide to environmental association analysis in landscape genomics. Molecular Ecology. 2015. pp. 4348–4370. doi:10.1111/mec.13322

71. Hoban S, Kelley JL, Lotterhos KE, Antolin MF, Bradburd G, Lowry DB, et al. Finding the Genomic Basis of Local Adaptation: Pitfalls, Practical Solutions, and Future Directions. Am Nat. 2016;188: 379–397. doi:10.1086/688018

72. de Villemereuil P, Gaggiotti OE, Mouterde M, Till-Bottraud I. Common garden experiments in the genomic era: new perspectives and opportunities. Heredity (Edinb). 2016;116: 249–254. doi:10.1038/hdy.2015.93

73. Waters JM, McCulloch GA. Reinventing the wheel? Reassessing the roles of gene flow, sorting and convergence in repeated evolution. Mol Ecol. 2021;30: 4162–4172. doi:10.1111/mec.16018

74. Charlesworth B, Jensen JD. Effects of Selection at Linked Sites on Patterns of Genetic Variability. Annu Rev Ecol Evol Syst. 2021;52: 177–197. doi:10.1146/annurev-ecolsys-010621-044528

75. Cutter AD, Payseur BA. Genomic signatures of selection at linked sites: unifying the disparity among species. Nat Rev Genet. 2013;14: 262–274. doi:10.1038/nrg3425

76. Yeaman S, Whitlock MC. The genetic architecture of adaptation under migration-selection balance. Evolution (N Y). 2011;65: 1897–1911. doi:10.1111/j.1558-5646.2011.01269.x

77. Yeaman S. Genomic rearrangements and the evolution of clusters of locally adaptive loci. Proceedings of the National Academy of Sciences. 2013;110. doi:10.1073/pnas.1219381110

78. Samuk K, Owens GL, Delmore KE, Miller SE, Rennison DJ, Schluter D. Gene flow and selection interact to promote adaptive divergence in regions of low recombination. Mol Ecol. 2017;26: 4378–4390. doi:10.1111/mec.14226

79. van der Heijden ESM, Näsvall K, Seixas FA, Nobre CEB, Maia ACD, Salazar-Carrión P, et al. Genomics of Neotropical biodiversity indicators: Two butterfly radiations with rampant chromosomal rearrangements and hybridization. Proc Natl Acad Sci U S A. 2025;122. doi:10.1073/pnas.2410939122

80. Gauthier J, Meier J, Legeai F, McClure M, Whibley A, Bretaudeau A, et al. First chromosome scale genomes of ithomiine butterflies (Nymphalidae: Ithomiini): Comparative models for mimicry genetic studies. Mol Ecol Resour. 2023;23: 872–885. doi:10.1111/1755-0998.13749

81. McClure M, Dutrillaux B, Dutrillaux A-M, Lukhtanov V, Elias M. Heterozygosity and Chain Multivalents during Meiosis Illustrate Ongoing Evolution as a Result of Multiple Holokinetic Chromosome Fusions in the Genus <b><i>Melinaea</i></b> (Lepidoptera, Nymphalidae). Cytogenet Genome Res. 2017;153: 213–222. doi:10.1159/000487107

82. Srinivasan A, Giri A, Gupta V. Structural and functional diversities in lepidopteran serine proteases. Cell Mol Biol Lett. 2006;11. doi:10.2478/s11658-006-0012-8

83. Cerenius L, Lee BL, Söderhäll K. The proPO-system: pros and cons for its role in invertebrate immunity. Trends Immunol. 2008;29: 263–271. doi:10.1016/j.it.2008.02.009

84. Kanost MR, Jiang H. Clip-domain serine proteases as immune factors in insect hemolymph. Curr Opin Insect Sci. 2015;11: 47–55. doi:10.1016/j.cois.2015.09.003

85. Gautam S, Kunte K. Adaptive plasticity in wing melanisation of a montane butterfly across a Himalayan elevational gradient. Ecol Entomol. 2020;45: 1272–1283. doi:10.1111/een.12911

86. Guppy CS. The adaptive significance of alpine melanism in the butterfly Parnassius phoebus F. (Lepidoptera: Papilionidae). Oecologia. 1986;70: 205– 213. doi:10.1007/BF00379241

87. MacLean HJ, Kingsolver JG, Buckley LB. Historical changes in thermoregulatory traits of alpine butterflies reveal complex ecological and evolutionary responses to recent climate change. Climate Change Responses. 2016;3: 13. doi:10.1186/s40665-016-0028-x

88. Ki TLT, Beale CM, Huertas B, Hill JK. Examining elevation and thermoregulatory trait differences of endemic tropical swallowtail butterflies to assess their vulnerability to climate change. Insect Conserv Divers. 2024;17: 788–799. doi:10.1111/icad.12744

89. Günter F, Beaulieu M, Freiberg KF, Welzel I, Toshkova N, Žagar A, et al. Genotype-environment interactions rule the response of a widespread butterfly to temperature variation. J Evol Biol. 2020;33: 920–929. doi:10.1111/jeb.13623

90. Rosa E, Saastamoinen M. Beyond thermal melanism: association of wing melanization with fitness and flight behaviour in a butterfly. Anim Behav. 2020;167: 275–288. doi:10.1016/j.anbehav.2020.07.015

91. Yuan M-L, Zhang Q-L, Zhang L, Jia C-L, Li X-P, Yang X-Z, et al. Mitochondrial phylogeny, divergence history and high-altitude adaptation of grassland caterpillars (Lepidoptera: Lymantriinae: Gynaephora) inhabiting the Tibetan Plateau. Mol Phylogenet Evol. 2018;122: 116–124. doi:10.1016/j.ympev.2018.01.016

92. Zhang Q-L, Zhang L, Yang X-Z, Wang X-T, Li X-P, Wang J, et al. Comparative transcriptomic analysis of Tibetan Gynaephora to explore the genetic basis of insect adaptation to divergent altitude environments. Sci Rep. 2017;7: 16972. doi:10.1038/s41598-017-17051-4

93. Yeaman S. Evolution of polygenic traits under global vs local adaptation. Genetics. 2022;220. doi:10.1093/genetics/iyab134

94. Martin SH, Jiggins CD. Genomic Studies of Adaptation in Natural Populations. Encyclopedia of Life Sciences. Wiley; 2013. doi:10.1002/9780470015902.a0024613

95. Josephs EB, Wright SI, Stinchcombe JR, Schoen DJ. The Relationship between Selection, Network Connectivity, and Regulatory Variation within a Population of Capsella grandiflora. Genome Biol Evol. 2017;9: 1099–1109. doi:10.1093/gbe/evx068

96. Mähler N, Wang J, Terebieniec BK, Ingvarsson PK, Street NR, Hvidsten TR. Gene co-expression network connectivity is an important determinant of selective constraint. PLoS Genet. 2017;13: e1006402. doi:10.1371/journal.pgen.1006402

97. R Core Team. R: A Language and Environment for Statistical Computing. R Foundation for Statistical Computing; 2024.

98. Briscoe AD, Macias-Muñoz A, Kozak KM, Walters JR, Yuan F, Jamie GA, et al. Female Behaviour Drives Expression and Evolution of Gustatory Receptors in Butterflies. PLoS Genet. 2013;9: e1003620. doi:10.1371/journal.pgen.1003620

99. Kronforst MR, Hansen MEB, Crawford NG, Gallant JR, Zhang W, Kulathinal RJ, et al. Hybridization Reveals the Evolving Genomic Architecture of Speciation. Cell Rep. 2013;5: 666–677. doi:10.1016/j.celrep.2013.09.042

100. Martin SH, Dasmahapatra KK, Nadeau NJ, Salazar C, Walters JR, Simpson F, et al. Genome-wide evidence for speciation with gene flow in *Heliconius* butterflies. Genome Res. 2013;23: 1817–1828. doi:10.1101/gr.159426.113

101. Supple MA, Hines HM, Dasmahapatra KK, Lewis JJ, Nielsen DM, Lavoie C, et al. Genomic architecture of adaptive color pattern divergence and convergence in *Heliconius* butterflies. Genome Res. 2013;23: 1248–1257. doi:10.1101/gr.150615.112

102. Nadeau NJ, Ruiz M, Salazar P, Counterman B, Medina JA, Ortiz-Zuazaga H, et al. Population genomics of parallel hybrid zones in the mimetic butterflies, H. melpomene and H. erato. Genome Res. 2014;24: 1316–1333. doi:10.1101/gr.169292.113

103. Martin SH, Möst M, Palmer WJ, Salazar C, McMillan WO, Jiggins FM, et al. Natural Selection and Genetic Diversity in the Butterfly *Heliconius melpomene*. Genetics. 2016;203: 525–541. doi:10.1534/genetics.115.183285

104. Nadeau NJ, Pardo-Diaz C, Whibley A, Supple MA, Saenko S V., Wallbank RWR, et al. The gene cortex controls mimicry and crypsis in butterflies and moths. Nature. 2016;534: 106–110. doi:10.1038/nature17961

105. Wallbank RWR, Baxter SW, Pardo-Diaz C, Hanly JJ, Martin SH, Mallet J, et al. Evolutionary Novelty in a Butterfly Wing Pattern through Enhancer Shuffling. PLoS Biol. 2016;14: e1002353. doi:10.1371/journal.pbio.1002353

106. Van Belleghem SM, Rastas P, Papanicolaou A, Martin SH, Arias CF, Supple MA, et al. Complex modular architecture around a simple toolkit of wing pattern genes. Nat Ecol Evol. 2017;1: 0052. doi:10.1038/s41559-016-0052

107. Rueda-M N, Pardo-Diaz C, Montejo-Kovacevich G, McMillan WO, Kozak KM, Arias CF, et al. Genomic evidence reveals three W-autosome fusions in Heliconius butterflies. PLoS Genet. 2024;20: e1011318. doi:10.1371/journal.pgen.1011318

108. Jay P, Leroy M, Le Poul Y, Whibley A, Arias M, Chouteau M, et al. Association mapping of colour variation in a butterfly provides evidence that a supergene locks together a cluster of adaptive loci. Philosophical Transactions of the Royal Society B. 2022;377. doi:10.1098/rstb.2021.0193

109. Kozak KM, Joron M, McMillan WO, Jiggins CD. Rampant Genome-Wide Admixture across the *Heliconius* Radiation. Genome Biol Evol. 2021;13. doi:10.1093/gbe/evab099

110. Jay P, Chouteau M, Whibley A, Bastide H, Parrinello H, Llaurens V, et al. Mutation load at a mimicry supergene sheds new light on the evolution of inversion polymorphisms. Nat Genet. 2021;53: 288–293. doi:10.1038/s41588-020-00771-1

111. Moest M, Van Belleghem SM, James JE, Salazar C, Martin SH, Barker SL, et al. Selective sweeps on novel and introgressed variation shape mimicry loci in a butterfly adaptive radiation. PLoS Biol. 2020;18: e3000597. doi:10.1371/journal.pbio.3000597

112. González-Rojas MF, Darragh K, Robles J, Linares M, Schulz S, McMillan WO, et al. Chemical signals act as the main reproductive barrier between sister and mimetic *Heliconius* butterflies. Proceedings of the Royal Society B: Biological Sciences. 2020;287. doi:10.1098/rspb.2020.0587

113. Curran E V., Stankowski S, Pardo-Diaz C, Salazar C, Linares M, Nadeau NJ. Müllerian mimicry of a quantitative trait despite contrasting levels of genomic divergence and selection. Mol Ecol. 2020;29: 2016–2030. doi:10.1111/mec.15460

114. Kučka M, Chan YF. HMW DNA extraction using magnetic beads v1. 2022. doi:10.17504/protocols.io.b46bqzan

115. Denton A, Yatsenko H, Kovalevskaia A, Ho C, E Houliston K, Howard C. Sanger Tree of Life Wet Laboratory Protocol Collection v2. 2025. doi:10.17504/protocols.io.8epv5xxy6g1b/v3

116. Howard C, Denton A, Jackson B, Bates A, Jay J, Yatsenko H, et al. On the path to reference genomes for all biodiversity: lessons learned and laboratory protocols created in the Sanger Tree of Life core laboratory over the first 2000 species. 2025. doi:10.1101/2025.04.11.648334

117. Houliston K, Howard C, Howe K, A. McCarthy S, Wood J, Holroyd N, et al. Project Psyche sample collection to genome assembly publication workflow v1. 2025. doi:10.17504/protocols.io.yxmvmbk1bg3p/v1

118. Holst F, Bolger AM, Kindel F, Günther C, Maß J, Triesch S, et al. Helixer: ab initio prediction of primary eukaryotic gene models combining deep learning and a hidden Markov model. Nat Methods. 2025. doi:10.1038/s41592-025-02939-1

119. Emms DM, Liu Y, Belcher L, Holmes J, Kelly S. OrthoFinder: improved phylogenetic orthology inference with enhanced accuracy and scalability. Nat Methods. 2026. doi:10.1038/s41592-026-03126-6

120. Paradis E, Schliep K. ape 5.0: an environment for modern phylogenetics and evolutionary analyses in R. Bioinformatics. 2019;35: 526–528. doi:10.1093/bioinformatics/bty633

121. Xu S, Li L, Luo X, Chen M, Tang W, Zhan L, et al. *Ggtree* : A serialized data object for visualization of a phylogenetic tree and annotation data. iMeta. 2022;1. doi:10.1002/imt2.56

122. Mölder F, Jablonski KP, Letcher B, Hall MB, Tomkins-Tinch CH, Sochat V, et al. Sustainable data analysis with Snakemake. F1000Res. 2021;10: 33. doi:10.12688/f1000research.29032.1

123. Chen S, Zhou Y, Chen Y, Gu J. fastp: an ultra-fast all-in-one FASTQ preprocessor. Bioinformatics. 2018;34: i884–i890. doi:10.1093/bioinformatics/bty560

124. Danecek P, Bonfield JK, Liddle J, Marshall J, Ohan V, Pollard MO, et al. Twelve years of SAMtools and BCFtools. Gigascience. 2021;10. doi:10.1093/gigascience/giab008

125. Broad Institute. Picard toolkit. Broad Institute, GitHub repository. 2019 [cited 3 Aug 2026]. Available: https://broadinstitute.github.io/picard/

126. McKenna A, Hanna M, Banks E, Sivachenko A, Cibulskis K, Kernytsky A, et al. The Genome Analysis Toolkit: A MapReduce framework for analyzing next-generation DNA sequencing data. Genome Res. 2010;20: 1297–1303. doi:10.1101/gr.107524.110

127. Browning BL, Zhou Y, Browning SR. A One-Penny Imputed Genome from Next-Generation Reference Panels. The American Journal of Human Genetics. 2018;103: 338–348. doi:10.1016/j.ajhg.2018.07.015

128. Browning BL, Tian X, Zhou Y, Browning SR. Fast two-stage phasing of large-scale sequence data. The American Journal of Human Genetics. 2021;108: 1880–1890. doi:10.1016/j.ajhg.2021.08.005

129. Zhou X, Stephens M. Genome-wide efficient mixed-model analysis for association studies. Nat Genet. 2012;44: 821–824. doi:10.1038/ng.2310

130. Hollister J, Shah T, Nowosad J, Robitaille AL, Beck MW, Johnson M. elevatr: Access Elevation Data from Various APIs. 2025 [cited 3 Aug 2026]. Available: https://github.com/usepa/elevatr/

131. Quinlan AR, Hall IM. BEDTools: a flexible suite of utilities for comparing genomic features. Bioinformatics. 2010;26: 841–842. doi:10.1093/bioinformatics/btq033

132. Wright MW, Bruford EA. Human and orthologous gene nomenclature. Gene. 2006;369: 1–6. doi:10.1016/j.gene.2005.10.029

133. Turner JRG, Sheppard PM. Absence of crossing-over in female butterflies (Heliconius). Heredity (Edinb). 1975;34: 265–269. doi:10.1038/hdy.1975.29

134. Martin SH, Davey JW, Salazar C, Jiggins CD. Recombination rate variation shapes barriers to introgression across butterfly genomes. PLoS Biol. 2019;17: e2006288. doi:10.1371/journal.pbio.2006288

135. Öztürk-Çolak A, Marygold SJ, Antonazzo G, Attrill H, Goutte-Gattat D, Jenkins VK, et al. FlyBase: updates to the Drosophila genes and genomes database. Genetics. 2024;227. doi:10.1093/genetics/iyad211

136. Buchfink B, Reuter K, Drost H-G. Sensitive protein alignments at tree-of-life scale using DIAMOND. Nat Methods. 2021;18: 366–368. doi:10.1038/s41592-021-01101-x

137. Wu T, Hu E, Xu S, Chen M, Guo P, Dai Z, et al. clusterProfiler 4.0: A universal enrichment tool for interpreting omics data. The Innovation. 2021;2: 100141. doi:10.1016/j.xinn.2021.100141

138. Yu Q, Fang S, Zhang Z, Jiggins CD. The transcriptome response of *Heliconius melpomene* larvae to a novel host plant. Mol Ecol. 2016;25: 4850–4865. doi:10.1111/mec.13826

139. Brien MN, Enciso-Romero J, Lloyd VJ, Curran E V., Parnell AJ, Morochz C, et al. The genetic basis of structural colour variation in mimetic *Heliconius* butterflies. Philosophical Transactions of the Royal Society B: Biological Sciences. 2022;377. doi:10.1098/rstb.2020.0505

140. Macias-Muñoz A, McCulloch KJ, Briscoe AD. Copy Number Variation and Expression Analysis Reveals a Nonorthologous Pinta Gene Family Member Involved in Butterfly Vision. Genome Biol Evol. 2017;9: 3398–3412. doi:10.1093/gbe/evx230

141. van Schooten B, Meléndez-Rosa J, Van Belleghem SM, Jiggins CD, Tan JD, McMillan WO, et al. Divergence of chemosensing during the early stages of speciation. Proceedings of the National Academy of Sciences. 2020;117: 16438–16447. doi:10.1073/pnas.1921318117

142. Hanly JJ, Wallbank RWR, McMillan WO, Jiggins CD. Conservation and flexibility in the gene regulatory landscape of heliconiine butterfly wings. Evodevo. 2019;10: 15. doi:10.1186/s13227-019-0127-4

143. Walters JR, Hardcastle TJ, Jiggins CD. Sex Chromosome Dosage Compensation in *Heliconius* Butterflies: Global yet Still Incomplete? Genome Biol Evol. 2015;7: 2545–2559. doi:10.1093/gbe/evv156

144. Pinharanda A, Rousselle M, Martin SH, Hanly JJ, Davey JW, Kumar S, et al. Sexually dimorphic gene expression and transcriptome evolution provide mixed evidence for a fast-Z effect in *Heliconius*. J Evol Biol. 2019;32: 194–204. doi:10.1111/jeb.13410

145. Rossi M, Hausmann AE, Thurman TJ, Montgomery SH, Papa R, Jiggins CD, et al. Visual mate preference evolution during butterfly speciation is linked to neural processing genes. Nat Commun. 2020;11: 4763. doi:10.1038/s41467-020-18609-z

146. Patro R, Duggal G, Love MI, Irizarry RA, Kingsford C. Salmon provides fast and bias-aware quantification of transcript expression. Nat Methods. 2017;14: 417–419. doi:10.1038/nmeth.4197

147. Soneson C, Love MI, Robinson MD. Differential analyses for RNA-seq: transcript-level estimates improve gene-level inferences. F1000Res. 2016;4: 1521. doi:10.12688/f1000research.7563.2

148. Csárdi G, Nepusz T. The igraph software package for complex network research. 2006.

