## Supplementary material for "Altitude-associated genetic variation is highly repeatable in 11 species of tropical butterflies": SuppFigs

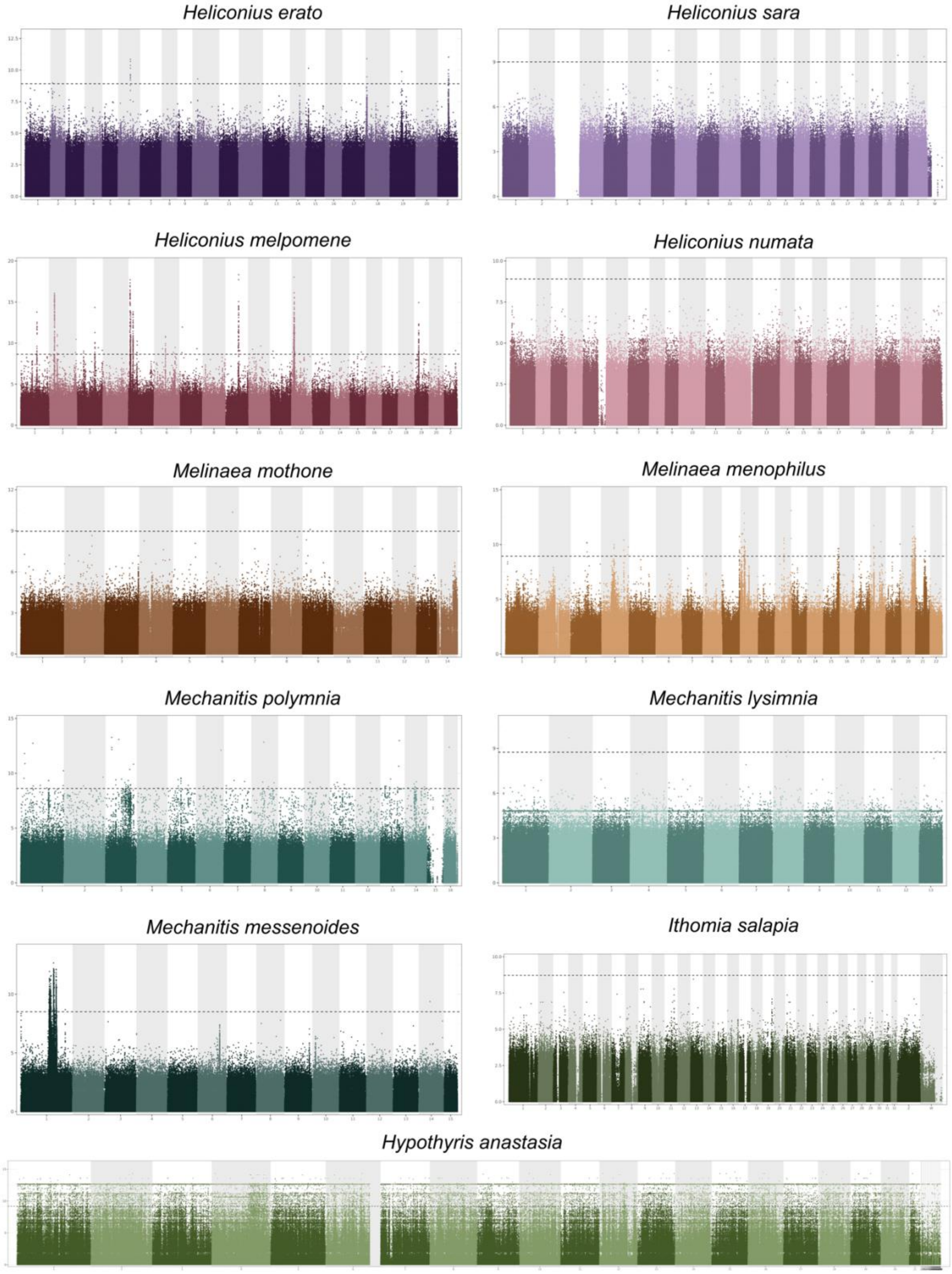


**S1 Fig. Intra-specific association with altitude is detected in all but two species.** Manhattan plots genotype-altitude association of all 11 species.

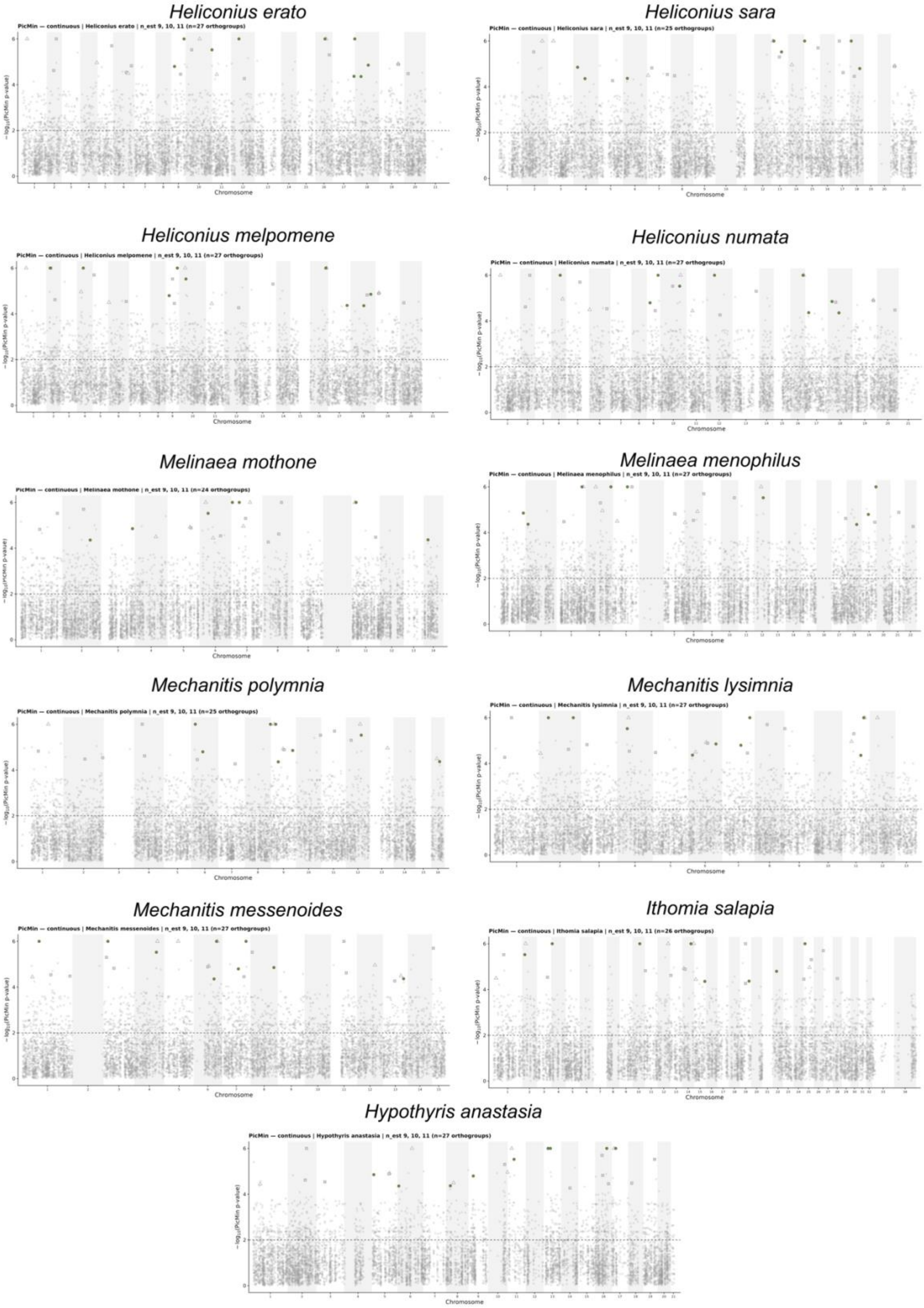


**S2 Fig. Repeatedly associated orthogroups are scattered across the genome in all species.** Repeatable PicMin hits in nine (triangle), 10 (square), and 11 (circle) species visualised on all assemblies.

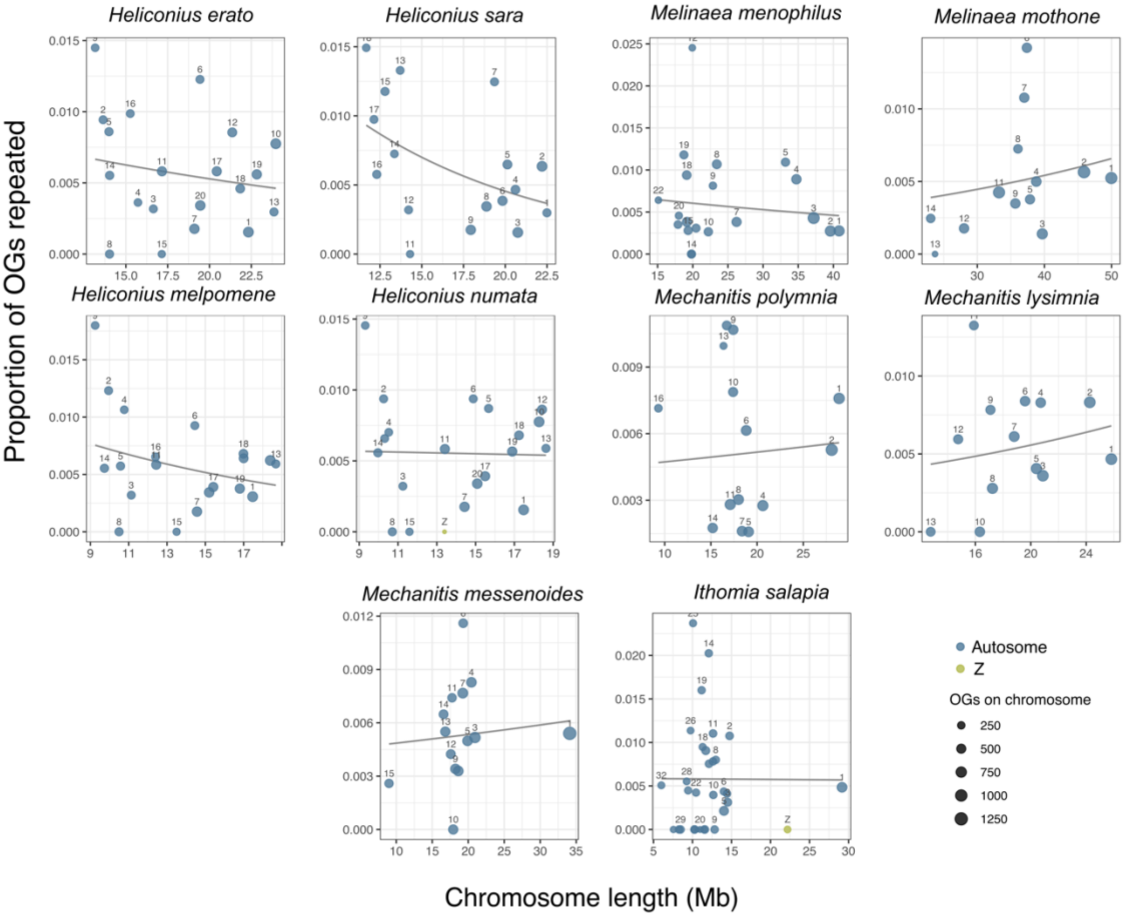


**S3 Fig. Recombination rate does not predict repeatability in this system.** Each panel shows one species. Each point is an autosome, plotting the proportion of its tested orthogroups that were repeated (PicMin $q < 0.01$) against its length (Mb). Points are sized by the number of orthogroups and labelled by chromosome number. The lines show binomial (quasibinomial) fits [with 95% CIs]. Shorter chromosomes are used as a proxy for higher recombination rate per base pair, however, note this expectation is unlikely to hold in Ithomiini species. No species showed a significant relationship, and the combined model across species was also non-significant (odds ratio per SD of length 0.96, 95% CI 0.87–1.06, $p = 0.47$; 182 autosomes). *Hypothyris anastasia* was excluded due to absence of a chromosome-level reference assembly.
